# Catalase is enzymatically active in *Helicobacter pylori* outer membrane vesicles and is detected in nuclear fractions of gastric epithelial cells

**DOI:** 10.64898/2026.12.02.770696

**Authors:** Nina Colon, Liam Gubbels, Angus Cramond, Jack K. Emery, Alain P. Gobert, Peter J. Jenks, Richard L. Ferrero

**Author notes:** Author to whom correspondence should be addressed: Professor Richard Ferrero, PhD Deputy Centre Head, Centre for Innate Immunity and Infectious Diseases Hudson Institute of Medical Research, 27-31 Wright Street, Clayton, Melbourne, Victoria 3168, Australia.

## Abstract

Urease and catalase are major virulence factors of many bacterial pathogens and are critical for colonization by the gastric bacterium *Helicobacter pylori*. Both are characterized as cytoplasmic proteins, although each has also been reported at the bacterial surface and in culture supernatants. We hypothesized that they may be secreted with bacterial extracellular vesicles (EVs), commonly known as outer membrane vesicles (OMVs) in Gram-negative bacteria. Western blotting identified urease (UreA, UreB) and catalase (KatA) subunits in EV preparations from wild-type (WT) bacteria, and these preparations hydrolyzed urea and decomposed hydrogen peroxide at specific activities similar to those of sonicated whole bacteria. To establish whether these activities were vesicle-associated, EV preparations were resolved by size-exclusion chromatography and the fractions assayed for particle number, protein, urease and catalase.

Catalase activity was maximal in the particle-containing fractions, whereas urease activity there was at background levels and instead peaked in later, particle-free fractions. Catalase is therefore a bona fide component of the EV proteome, whereas the urease activity of EV preparations derives from soluble enzyme that co-purifies with the particles. Consistent with this, WT EVs protected Δ*katA* mutant bacteria against reactive oxygen stress but conferred no urea-dependent acid resistance on urease mutants. Neither bacterial nor EV-associated catalase promoted survival in macrophages. Importantly, catalase was recovered in the nuclear fraction of epithelial cells exposed to *H. pylori* EVs. We propose that *H. pylori* EVs deliver catalytically active catalase into epithelial cells.

**IMPORTANCE:** *Helicobacter pylori* infects nearly one half of the world population and causes stomach cancer. The bacterium releases nano-sized vesicles carrying many proteins, including two factors that it needs to establish infection, urease and catalase. We found that both enzymes were associated with vesicle preparations in catalytically active forms, but that only catalase activity was genuinely associated with the vesicles, whereas urease co-purified with the particles. Vesicle-borne catalase protected bacteria against a toxic oxidant and reached the nucleus-containing fraction of human stomach cells. This identifies vesicles as a mechanism by which *H. pylori* delivers an active enzyme into host cells. Furthermore, it shows that enzyme activity in vesicle preparations may arise from free secreted proteins co-purifying with vesicles.

## INTRODUCTION

The Gram-negative bacterium *Helicobacter pylori* has adapted to life in the stomach by developing virulence factors that allow it to protect itself from the harsh conditions in this unique ecological niche. Two of these factors, urease and catalase, have been shown to be important for

*H. pylori* colonization in animal infection models (1–3). The importance of these factors for *H. pylori* virulence is underlined by the fact that urease and catalase are amongst the most abundant proteins produced by the bacterium, corresponding to approximately 10% and 5%, respectively, of its total proteome (4, 5). They are, however, two among several major virulence determinants of this organism, which include the vacuolating cytotoxin VacA and the *cag* pathogenicity island effector, CagA.

Urease catalyzes the hydrolysis of urea to ammonia and carbon dioxide, thereby producing an “ammonium cloud” that protects *H. pylori* from gastric acidity (4, 6, 7). *H. pylori* urease comprises two subunits, UreA (27 kDa) and UreB (62 kDa) (8, 9), which form a dodecameric complex (10). This is unusual, as classical ureases typically comprise three subunits (UreA, B, C) (11). Urease activity in *H. pylori* is dependent on the accessory proteins UreE-UreH (12), which together deliver and insert the two nickel ions required at each active site: UreE acts as a nickel metallochaperone, while UreF, UreG and UreH form the GTP-dependent activation complex that loads nickel onto apo-urease. The activity of cytoplasmic urease is further regulated by a pH-dependent urea channel, UreI (13). Isogenic *H. pylori* mutant bacteria deficient in urease activity were unable to colonize the gastric mucosa in several animal infection studies (1, 2). It should be noted, however, that one report suggested that this may be strain-dependent, as urease-deficient mutants of the *H. pylori* SS1 strain were not able to colonize the murine stomach, whereas the related PMSS1 strain was colonization competent (14).

*H. pylori* catalase is a homotetramer of the KatA subunit, composed of 505 amino acids (15, 16).

This enzyme protects the bacterium against reactive oxygen species (ROS), such as those produced by macrophages and neutrophils, through the decomposition of hydrogen peroxide to water and oxygen (17). Catalase was found to be dispensable for the establishment of infection but required for persistent colonization of the mouse stomach (3), suggesting that it is less critical than urease for the initial stages of infection. This may be attributed to the fact that *H. pylori* has several enzymes capable of mediating antioxidant defense, such as superoxide dismutase, alkylhydroperoxide reductase, KatA-associated protein (KapA) and a thiol-linked thiol peroxidase (17).

Given the actions of urease and catalase against environmental stresses, it could be assumed that these enzymes are membrane-associated and surface-exposed. In fact, the structural subunits of these enzymes lack N-terminal signal peptide sequences (15, 18, 19) and, based on their biochemical characteristics, are defined in the UniProt database as cytoplasmic proteins. Biochemical studies demonstrated that *H. pylori* urease and catalase subunits can be found in cytoplasmic and cell membrane-associated compartments (3, 20–22). These enzymes have, however, been reported to become surface-exposed, and even secreted (15, 18), but the mechanism for their secretion remains unknown. An important caveat to this literature is that surface localization of urease has also been attributed to adsorption of cytoplasmic protein released by bacterial autolysis (21), so that the distinction between authentic export and passive association with the bacterial surface has not always been resolved. We propose that one possible mechanism is via outer membrane vesicles (OMVs), produced by gram-negative bacteria (23, 24), which we will refer to here as bacterial extracellular vesicles (EVs).

Bacterial EVs are spherical bi-layered structures that are constitutively released from bacterial membranes, ranging from 20-400 nm in size, and contain various cargo originating from the parental bacteria (23–25). These vesicles have been shown to function in cell-cell communication, biofilm formation and the transfer of their cargo into host cells (26–28). Consistent with our hypothesis that *H. pylori* EVs may be responsible for urease and catalase secretion, proteomic (29–31) and immunogold labeling (32) studies detected urease and catalase subunits in *H. pylori* EVs. Additionally, *H. pylori* EVs were reported to deliver the UreA subunit into gastric epithelial cells of the AGS cell line (33).

The presence of a protein in an EV preparation does not establish that it is functional, and relatively few studies have measured the catalytic activity of EV-associated enzymes. As examples: *Pseudomonas aeruginosa* EVs carry an active β-lactamase that protects co-incubated antibiotic-susceptible bacteria (34) and an active aminopeptidase (35); *Bacteroides fragilis* EVs are selectively enriched in active glycosidases and proteases that liberate nutrients for the wider community (36); and *Escherichia coli* EVs deliver the pore-forming toxin ClyA in a folded, active conformation (37). In *H. pylori*, EV-associated VacA retains vacuolating activity for host cells (38, 39), and EV-associated catalase was reported to consume H**_2_**O**_2_** in cell-free assays (32). A recurring difficulty in the literature is that enzymatic activity measured in a vesicle preparation may arise from soluble protein that co-purifies with vesicles, or from protein adsorbed to the vesicle surface, rather than from genuine luminal cargo. Discriminating between these possibilities is important.

Although urease and catalase subunits are associated with *H. pylori* EVs, it was unclear whether these multimeric proteins were catalytically active, whether the activities measured in EV preparations are genuinely vesicle-associated and whether EVs might transport the active forms of these enzymes into host cells. This study sought to address these questions by characterizing the EVs from *H. pylori* wild type (WT) and isogenic Δ*ureA*, Δ*ureB* and Δ*katA* bacteria. We report that EV preparations hydrolyze urea and decompose hydrogen peroxide with specific activities similar to those of the parental bacteria. By performing size-exclusion chromatography, we showed that catalase activity co-fractionated with EVs, whereas urease activity was associated with free urease enzyme co-purifying with the EVs rather than as genuine cargo. We further show that EV-associated catalase protects *H. pylori* against ROS-mediated killing but that neither bacterial nor EV-associated catalase is required for survival within macrophages under our conditions. Finally, we report that active catalase is recovered in the nuclear fraction of epithelial cells exposed to EVs, suggesting a novel mechanism by which bacteria may regulate cellular functions.

## RESULTS

### Characterization of EVs from *H. pylori* WT and mutant bacteria lacking urease or catalase subunits

To study the roles of EV-associated urease and catalase, EVs from *H. pylori* WT, Δ*ureA*, Δ*ureB*, and Δ*katA* bacteria on the SS1 strain background were isolated and analyzed by nanoparticle tracking analysis (NTA). NTA measures the Brownian motion of individual particles in suspension and was used here to confirm that each preparation contained particles of the size expected for bacterial EVs, and at comparable concentrations, so that the WT and mutant preparations could be compared on an equivalent basis in the functional assays that follow. Although total particle numbers varied between the EV preparations, the particle size distributions of the EVs from *H. pylori* WT, Δ*ureA*, Δ*ureB*, and Δ*katA* bacteria were relatively homogeneous, with peak distributions observed at 96, 89, 83 and 95 nm, respectively (**Fig. 1A-D**).

**Figure 1.**
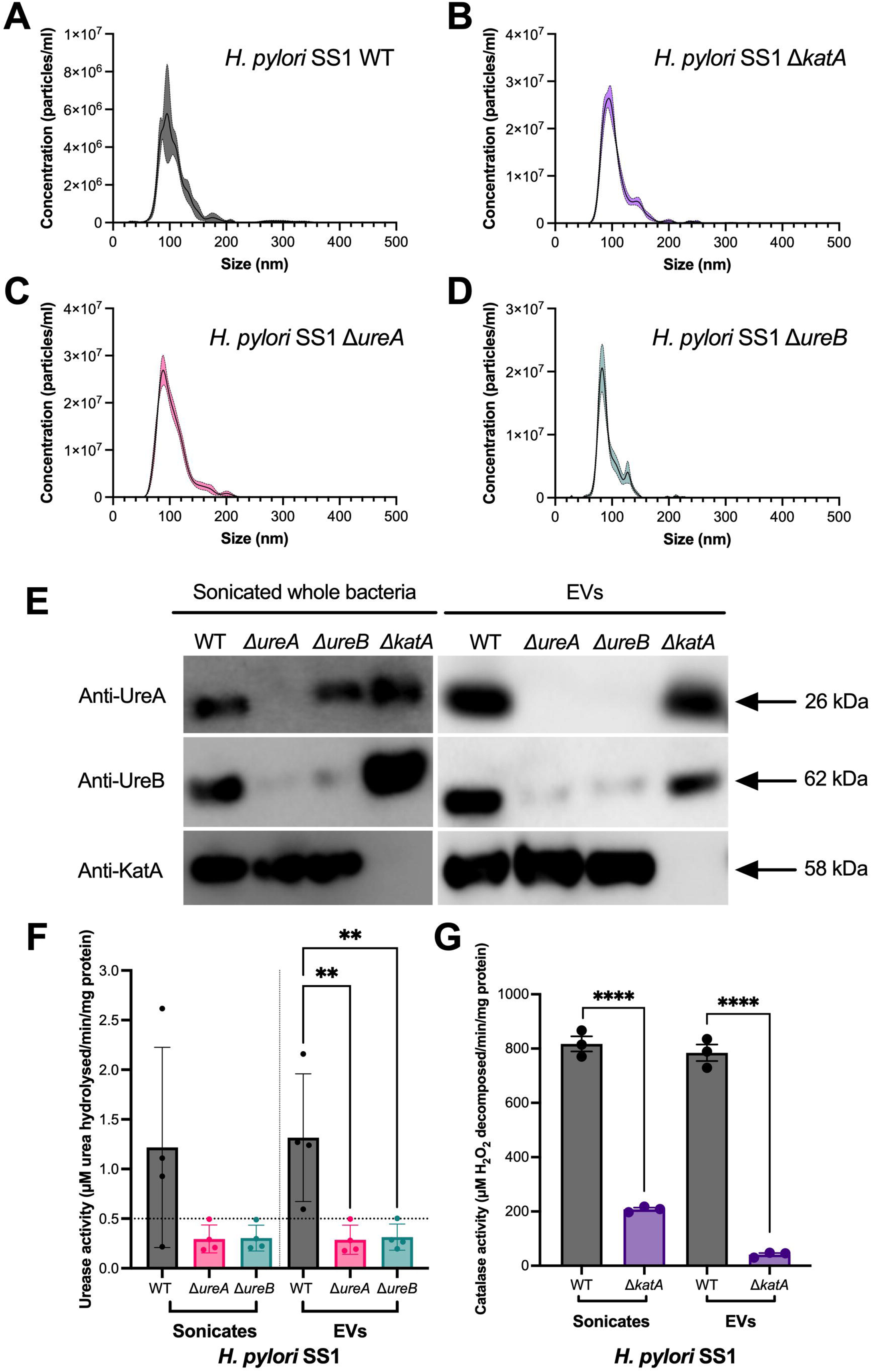
*H. pylori* EVs from WT and mutant bacteria have similar median sizes and particle numbers and contain UreA, UreB and KatA. (A-D) EV preparations from *H. pylori* SS1 WT (A), Δ*katA* (B), Δ*ureA* (C), and Δ*ureB* (D) mutants were characterized by size (nm) and particle numbers (particles/ml) using NTA. Shaded areas indicate standard deviations. (E) Western blot analysis of UreA, UreB, and KatA in sonicates and EV samples (7.5 µg protein/sample) from *H. pylori* SS1 WT, Δ*ureA*, Δ*ureB*, and Δ*katA* strains. Samples were probed with antibodies against UreA (26 kDa), UreB (62 kDa), and KatA (58 kDa). (F) Urease activity in sonicates and EVs from the same strains. Each sample (20 µg) was added to urea-indole medium and color change measured over two hours (540 nm) against standards from *Canavalia ensiformis* (0.1-0.01 U). The dashed line represents the minimum detection threshold. Differences between WT and Δ*ureA* and Δ*ureB* strains within the same group were analyzed by one-way ANOVA; **=p<0.01. Error bars represent mean ± SEM. Each data point corresponds to the means of technical replicates from n=3-4 independent experiments. (G) Catalase activity in sonicates and EVs from the same strains. Decomposition of 10 mM H_2_O_2_ by catalase in each sample (5 µg) was measured as a decrease in absorbance (240 nm). Differences between WT and Δ*katA* strains within the same group were analyzed by unpaired t-test; ****=p<0.0001. Error bars represent mean ± SEM. Each data point corresponds to the means of technical replicates from n=3 independent experiments.

We next analyzed the EVs for the presence of UreA, UreB and KatA by western blotting, using specific antibodies to each subunit (40, 41). As controls, we also analyzed sonicated samples of the corresponding whole bacteria. As expected, all three subunits were detected in both EV and sonicated samples from the *H. pylori* WT bacteria, whereas these samples were lacking the subunits in the respective mutant strains, thereby confirming that the gene disruption had been successful (**Fig. 1E**). The UreB subunit was lacking in both EV and sonicated samples from the Δ*ureA* bacteria, consistent with a polar effect of the insertion on the downstream *ureB* gene. Of more interest, the UreA subunit was detected in sonicates of the Δ*ureB* bacteria but was absent from the EVs of the same strain (**Fig. 1E**), indicating that UreA can be synthesized in the absence of UreB but is not recovered in vesicles under these conditions.

### EV preparations hydrolyze urea and decompose hydrogen peroxide at specific activities similar to those of the parental bacteria

Having confirmed the presence of the subunits of each enzyme in *H. pylori* EV preparations, we determined their enzymatic activities in comparison to sonicated whole cell preparations of the parental bacteria. EVs and sonicated samples from *H. pylori* WT and Δ*ureA* and Δ*ureB* bacteria were added in equivalent protein amounts to urea-indole medium to determine urease activity. WT sonicated samples and EVs showed similar levels of urea hydrolysis, with 1.21±0.504 and 1.31±0.321 µM of urea hydrolyzed/min/mg of protein, respectively (**Fig. 1F**). Mean hydrolysis by both sonicated samples and EVs of Δ*ureA* and Δ*ureB* bacteria were below the limit of detection, as expected. Differences between WT and mutant EVs were significant (p<0.01), with a similar trend observed for sonicated samples (**Fig. 1F**). Decomposition of H**_2_**O**_2_** was measured as a decrease in absorbance at 240 nm. WT sonicates and EVs showed similar levels of H**_2_**O**_2_** decomposition, with 817.3±27.85 and 784.4±30.543 µM H**_2_**O**_2_** hydrolyzed/min/mg of protein, respectively, and were significantly higher than the respective Δ*katA* samples (**Fig. 1G**; p<0.0001). The low levels of residual activity detected in the sonicated samples from the Δ*katA* bacteria may be attributed to background degradation of H**_2_**O**_2_**, as also noted by Odenbreit *et al*. (16). These data show that *H. pylori* EV preparations hydrolyze urea and decompose H**_2_**O**_2_** at specific activities comparable to those of the parental bacteria. They do not, however, establish where in the preparation each activity resides, a question we addressed next.

### Catalase activity, but not urease activity, co-fractionates with *H. pylori* extracellular vesicles

A protein detected in an EV preparation may be enclosed within the vesicle lumen, embedded in or adsorbed to the vesicle membrane, or simply co-purify as a soluble contaminant, since tangential flow filtration and ultracentrifugation retain soluble protein complexes of high molecular mass as efficiently as they retain vesicles. The *H. pylori* urease dodecamer has a mass of approximately 1.1 MDa and the KatA homotetramer approximately 240 kDa, so both are retained by the 100 kDa cut-off membranes used here irrespective of any vesicle association. To distinguish these possibilities, WT EV preparations were resolved by size-exclusion chromatography and the resulting fractions assayed in parallel for particle number, total protein, urease activity and catalase activity (**Figure 2**).

**Figure 2.**
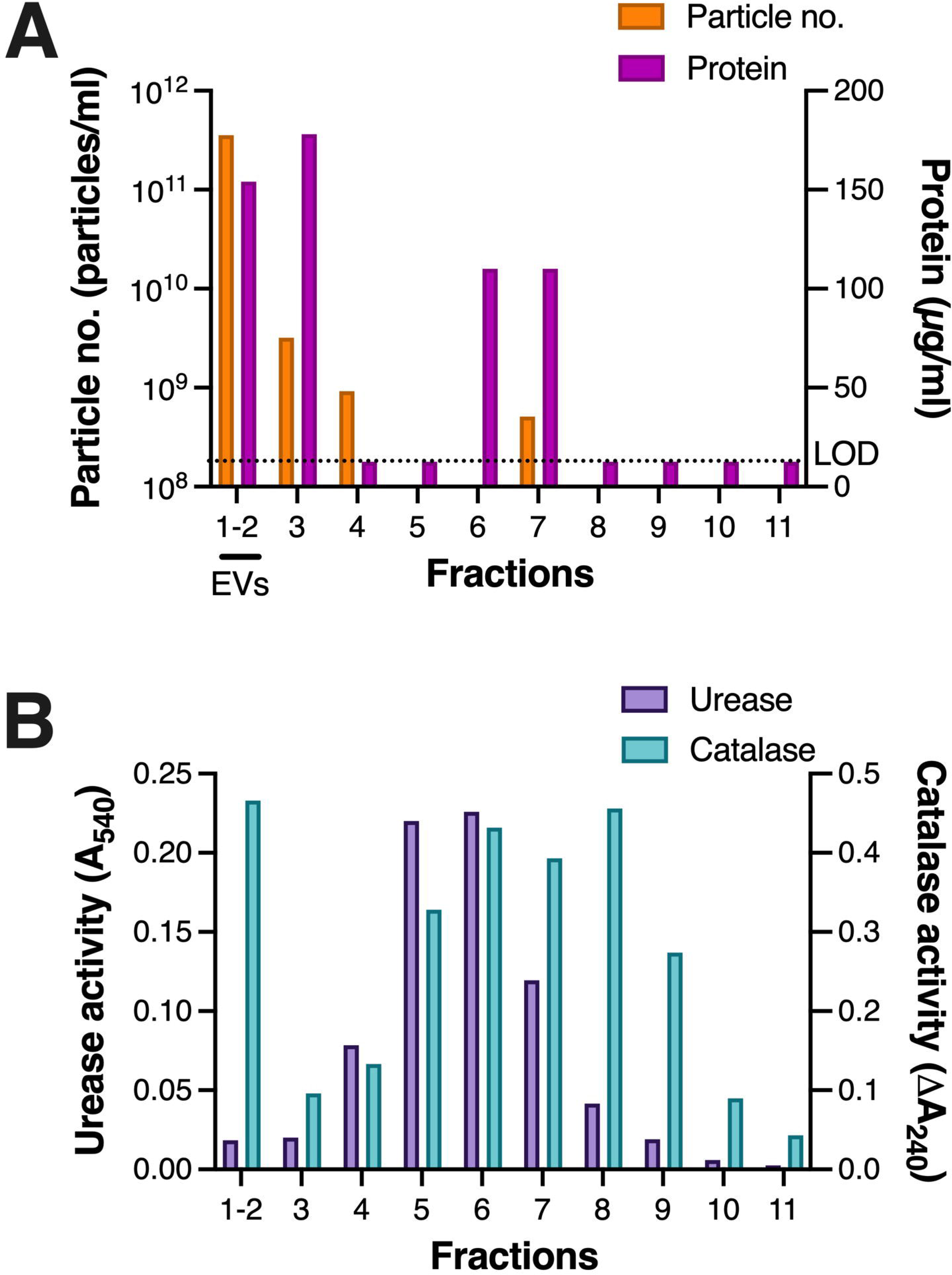
(new). Catalase activity, but not urease activity, co-fractionates with *H. pylori* extracellular vesicles. An EV preparation from *H. pylori* SS1 WT bacteria was resolved by size-exclusion chromatography and sequential fractions collected. Fractions 1 and 2 were pooled and contain the vesicles, as indicated by the bar beneath the *x*-axis of panel A. (A) Particle number determined by NTA (left axis, logarithmic scale, orange bars) and total protein concentration (right axis, µg/ml, magenta bars) for each fraction. The dotted line indicates the limit of detection (LOD) of the protein assay and refers to the right-hand axis. (B) Urease activity (left axis, A_540_, purple bars) and catalase activity (right axis, ΔA_240_, teal bars) measured on the same fractions. Catalase activity is maximal in the particle-containing fractions 1-2, in which urease activity is at background, whereas urease activity peaks in fractions 5 and 6, which contain few or no particles.

The majority of EV particles eluted in pooled fractions 1-2, containing approximately 3 × 10^11^ particles/ml, a value that fell roughly one hundred-fold by fraction 3, with only trace numbers detected in fractions 4 and 7 and none thereafter (**Figure 2A**). Total protein was distributed differently, with high levels in fractions 1-3 and a second peak in fractions 6 and 7 (**Figure 2A**). The vesicles are therefore resolved from the bulk of the soluble protein in the preparation, which elutes either immediately behind them in fraction 3, or later in fractions 6 and 7.

In these same fractions, the two enzymes behaved in opposite manners (**Figure 2B**). Urease activity in the particle-containing fractions was at background levels, with activity rising from fraction 4, peaking in fractions 5 and 6, and declining thereafter, indicating that all of the urease activity eluted in fractions containing few or no particles. Catalase activity showed the converse distribution, being maximal in the pooled vesicle fractions 1-2. Interestingly, small amounts of catalase activity were detected in fraction 3, yet it contained more protein than any other fraction.

A second, broader peak of catalase activity was present in fractions 5-9, several of which contained protein at or below the limit of detection of the protein assay. EV preparations therefore also contain a small quantity of free, soluble catalase in addition to the vesicle-associated enzyme. These data show that, first, catalase is genuinely associated with *H. pylori* EVs and, second, the urease activity measured in unfractionated EV preparations (**Fig. 1F**) most likely derives from soluble urease that is released by the bacteria, most plausibly through autolysis, as previously proposed for surface-associated urease (21). Thus, urease most likely co-purifies with, or adheres loosely to, vesicles during isolation, rather than from urease packaged as genuine EV cargo. The latter conclusion is consistent with the absence from *H. pylori* EV proteomes of most of the UreE-UreH accessory proteins required for urease maturation (31, 42), as well as recent evidence from our laboratory showing that EV-associated urease could be removed by protease treatment (43).

### EV-associated urease does not protect urease-deficient bacteria from acid

As urease appeared to be carried by EVs in a functional form, we hypothesized that exogenously supplied WT EVs should be expected to confer urea-dependent acid resistance on urease-deficient bacteria. To test this hypothesis, we exposed *H. pylori* SS1 WT, Δ*ureA* and Δ*ureB* bacteria to citrate buffer at pH 3.0 or pH 5.0, with or without 10 mM urea, in the presence or absence of WT EVs (50 µg/ml) (**Figure 3**). As expected, WT bacteria survived at pH 3.0 only when urea was supplied. Addition of WT EVs did not, however, restore survival of either urease mutant at pH 3.0 and did not measurably improve bacterial survival at pH 5.0 (**Figure 3**). Taken with the chromatography data above, the most likely explanation for this result is that EVs do not carry functional urease and that the urease activity detectable in unfractionated preparations is soluble and, when diluted into the assay, is neither retained at the bacterial surface nor positioned to generate a protective periplasmic ammonium cloud.

**Figure 3 (formerly Figure S2).**
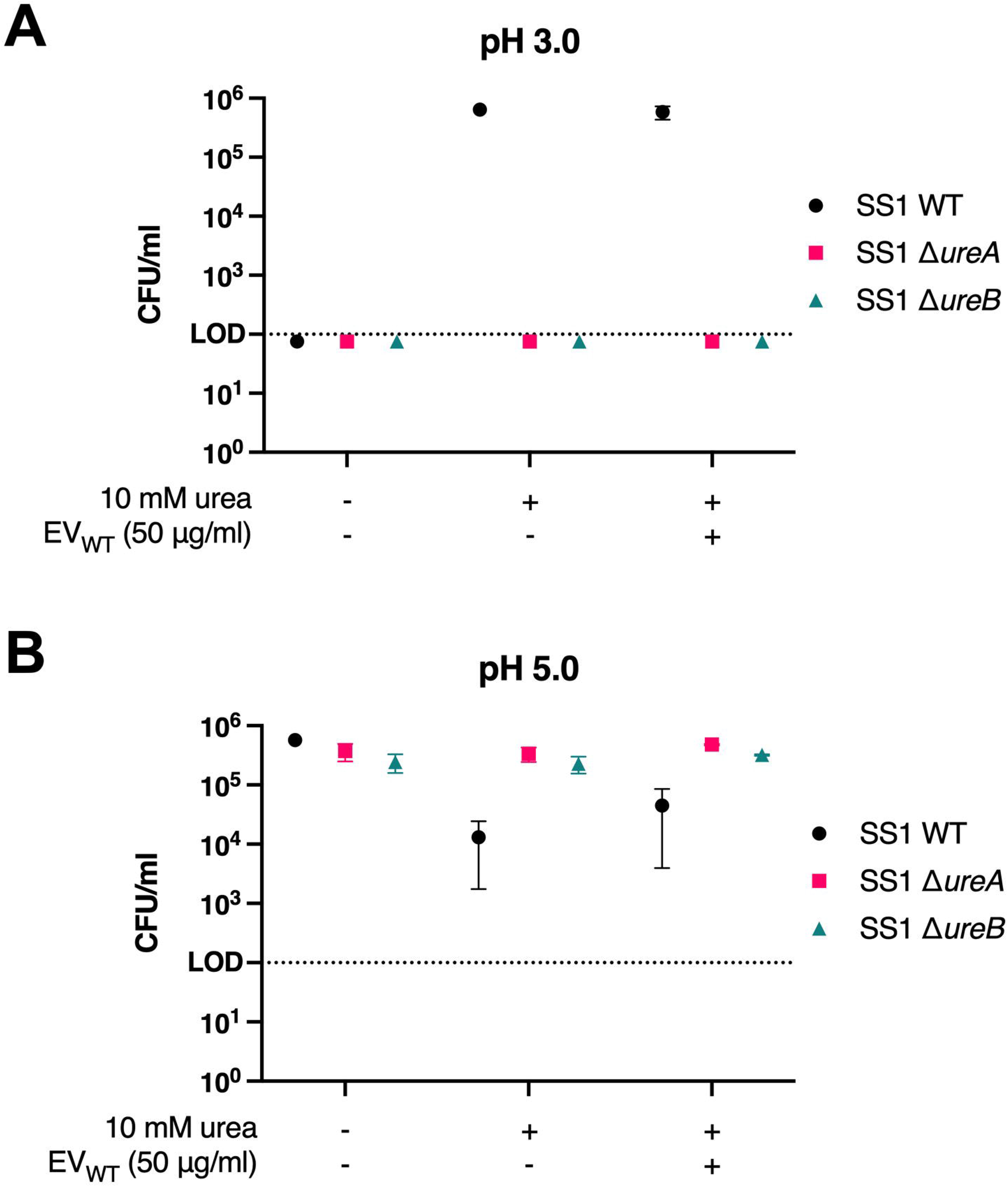
EVs do not protect *H. pylori* Δ*ureA* and Δ*ureB* mutant bacteria from killing by acid. *H. pylori* SS1 WT EVs (EVWT) (50 µg/ml) were added to *H. pylori* SS1 WT, Δ*ureA* and Δ*ureB* mutant bacteria (5x10^4^ bacteria/ml) prior to the addition of citrate buffer at either (A) pH 3.0 or (B) pH 5.0, with or without 10 mM urea. Cells were incubated for 2 hours at 37°C, then plated and viable counts determined. Dotted lines represent the limit of detection (LOD). Data points correspond to the means ± SEM of technical replicates (in duplicate) from two independent experiments.

### EV-associated catalase restores survival of catalase-deficient bacteria to WT levels

A previous study reported that *H. pylori* Δ*katA* mutants on the P12 strain background were able to survive in 1 mM H**_2_**O**_2_** that had been pre-incubated with EVs from the parental WT bacterium, using 40 µg/ml protein, equivalent to the number of EVs produced by 10^9^ colony-forming units (32). We adapted the method from that study by omitting the pre-incubation of H**_2_**O**_2_** with EVs, thereby challenging the bacteria directly and in a more biologically relevant condition. As expected, Δ*katA* bacteria were killed after 1 hour incubation in 1 mM H**_2_**O**_2_** (**Figure 4**). In contrast, addition of WT EVs at the time of the exposure of the Δ*katA* bacteria to H**_2_**O**_2_** resulted in survival of the mutant bacteria to similar levels as those observed for the WT bacteria (**Figure 4**). These results indicate that EV-associated catalase is able to protect *H. pylori* bacteria exposed to H**_2_**O**_2_**.

**Figure 4 (formerly Figure 2).**
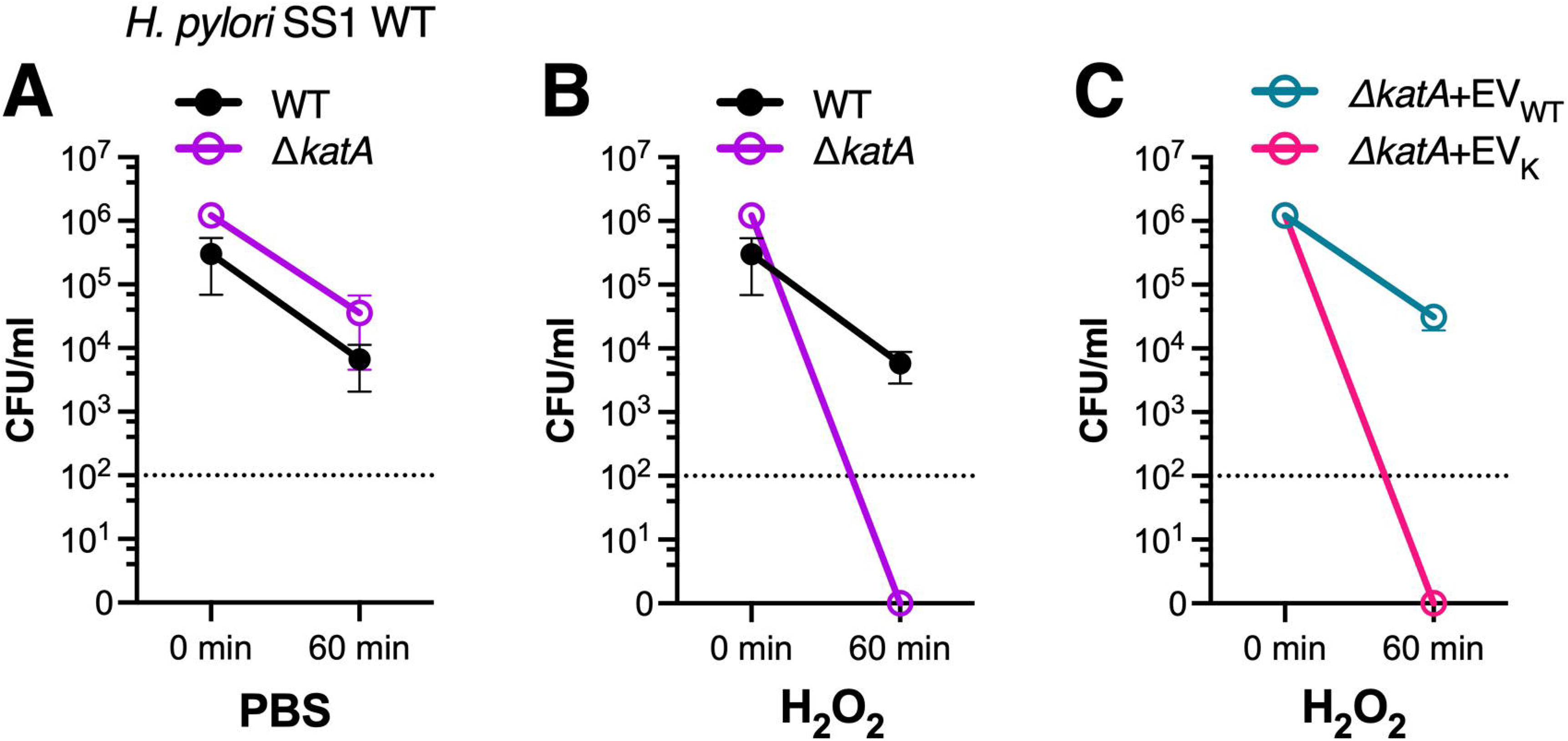
*H. pylori* Δ*katA* mutant bacteria are protected from ROS stress by EV-associated catalase. *H. pylori* SS1 WT and Δ*katA* bacteria were incubated in (A) PBS only or subjected to ROS stress with (B) 1 mM H_2_O_2_, for 1 hour. Bacteria were serially diluted and plated for viable counts (CFU/ml). (C) *H. pylori* SS1 Δ*katA* bacteria were exposed to 1 mM H_2_O_2_ for 1 hour and incubated with EVs from either WT (EVWT) or Δ*katA* (EVK) bacteria (40 µg/ml). Bacteria were serially diluted and plated to determine viable counts (CFU/ml). Error bars represent mean ± SEM. Dotted lines represent the limit of detection. Each data point corresponds to the means of technical replicates from n=3 or 2 (Δ*katA* in PBS) independent experiments.

### Catalase does not promote *H. pylori* survival in macrophages

*H. pylori* Δ*katA* bacteria were found to be much more sensitive to macrophage-mediated killing than WT bacteria, suggesting that catalase may be important for intracellular survival in macrophage phagosomes (44). To determine whether such a function may be fulfilled by EV-associated catalase, we incubated *H. pylori* WT or Δ*katA* bacteria with macrophage-differentiated THP-1 cells and mouse bone marrow-derived macrophages (BMDMs). The internalized bacteria were enumerated to determine bacterial survival at the indicated time points (**Figure 5**).

**Figure 5 (formerly Figure 3).**
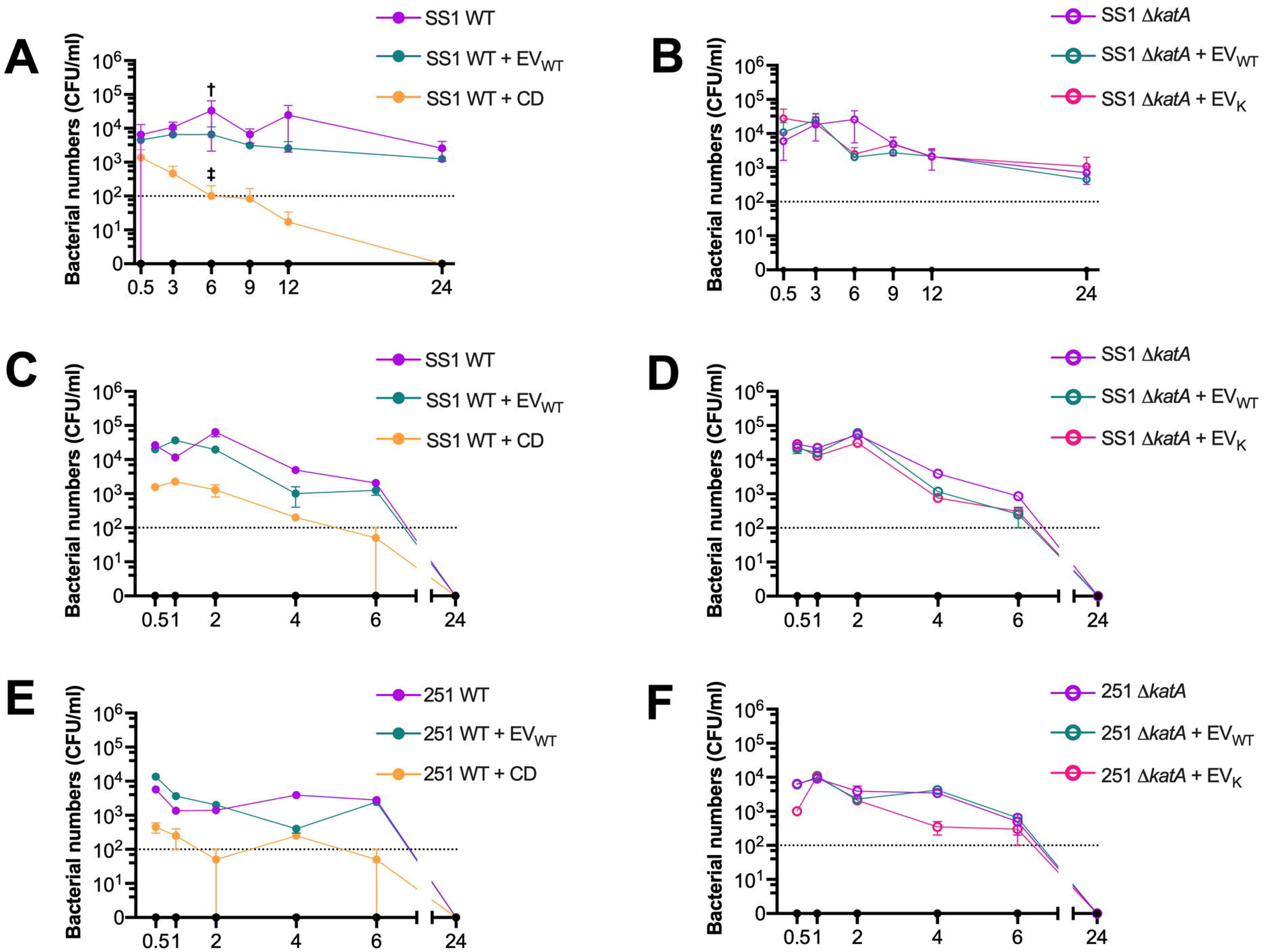
Catalase is not protective against *H. pylori* killing by macrophages. (A-B) THP-1-derived macrophages were incubated with *H. pylori* SS1 (A) WT or (B) Δ*katA* bacteria alone or with EVs from WT (EV_WT_) or Δ*katA* (EV_K_) strains (100 µg/ml). (C-F) BMDMs were incubated with *H. pylori* SS1 (C) WT, (D) Δ*katA*, *H. pylori* 251 (E) WT or (F) Δ*katA* bacteria alone or with EVs from the respective WT (EV_WT_) or Δ*katA* (EV_K_) bacteria (100 µg/ml). As a control, cells were treated with cytochalasin D (CD). At the indicated time-points, intracellular bacteria were detected by lysing host cells and bacterial survival determined by viable counts. Error bars represent ± SEM. Dotted lines represent the limit of detection. Data points correspond to the means of technical replicates (in duplicate) from either 3 (A-B) or 1 (C-F) independent experiment(s). Differences between treatments at each timepoint were analyzed by two-way ANOVA. † = SS1 WT vs SS1 WT EV_WT_, not significant; ‡= SS1 WT vs SS1 WT+CD, p<0.05.

Cytochalasin D (CD) was used as an inhibitor of phagocytosis. Contrary to previous findings (44), however, Δ*katA* bacteria were able to persist in THP-1 macrophages up to 24 hours’ incubation, with no significant differences in survival observed between WT and *katA* mutant bacteria (**Figure 5A, B**). Uptake of SS1 WT bacteria by THP-1 macrophages was significantly higher at 6 hours compared with CD-treated cells (P<0.05), however, this effect was not sustained past this time point (**Figure 5A**). Furthermore, the addition of EVs from either WT or mutant bacteria had no significant effect on bacterial survival, though did lead to slightly reduced intracellular survival of the bacteria at 6-12 hours’ incubation; these differences were not statistically significant (**Figure 5A, B**).

To ensure that the findings were not cell line- or bacterial strain-specific, we also incubated BMDMs with *H. pylori* WT and Δ*katA* bacteria on SS1 and 251 strain backgrounds. In contrast to the findings for the THP-1-derived macrophages, we observed no bacterial survival at 24 hours’ incubation (**Figure 5C-F**). Again, however, we found no significant differences in survival between WT and Δ*katA* mutants for either *H. pylori* strain, with or without the addition of EVs (**Figure 5C-F**). Taken together, these findings indicate that catalase, whether endogenous to the bacterium or supplied on EVs, does not promote the intracellular survival of *H. pylori* in the macrophage phagosome under the conditions tested.

### Catalase is recovered in the nuclear fraction of AGS cells

Previous work from our group showed that *H. pylori* EVs enter host cells and localize to the perinuclear region of AGS epithelial cells (28). Additionally, other researchers reported that *H. pylori* EVs facilitate the intracellular delivery to AGS cells of various virulence factors, including the UreA subunit, however, catalase was not investigated (33). To elucidate the localization of EV-delivered *H. pylori* catalase within host cells, AGS cells were incubated with EVs from WT, Δ*ureA*, Δ*ureB* or Δ*katA* bacteria, and the nuclear and cytoplasmic fractions separated as described previously (28). Western blotting analyses were performed on the fractions, with EVs from WT and Δ*katA* bacteria included as controls (**Figure 6A**). Cell fractionation was confirmed by detection of the nuclear and cytoplasmic markers, Lamin A/C and tubulin, respectively (**Figure 6A**, **S1**).

**Figure 6 (formerly Figure 4).**
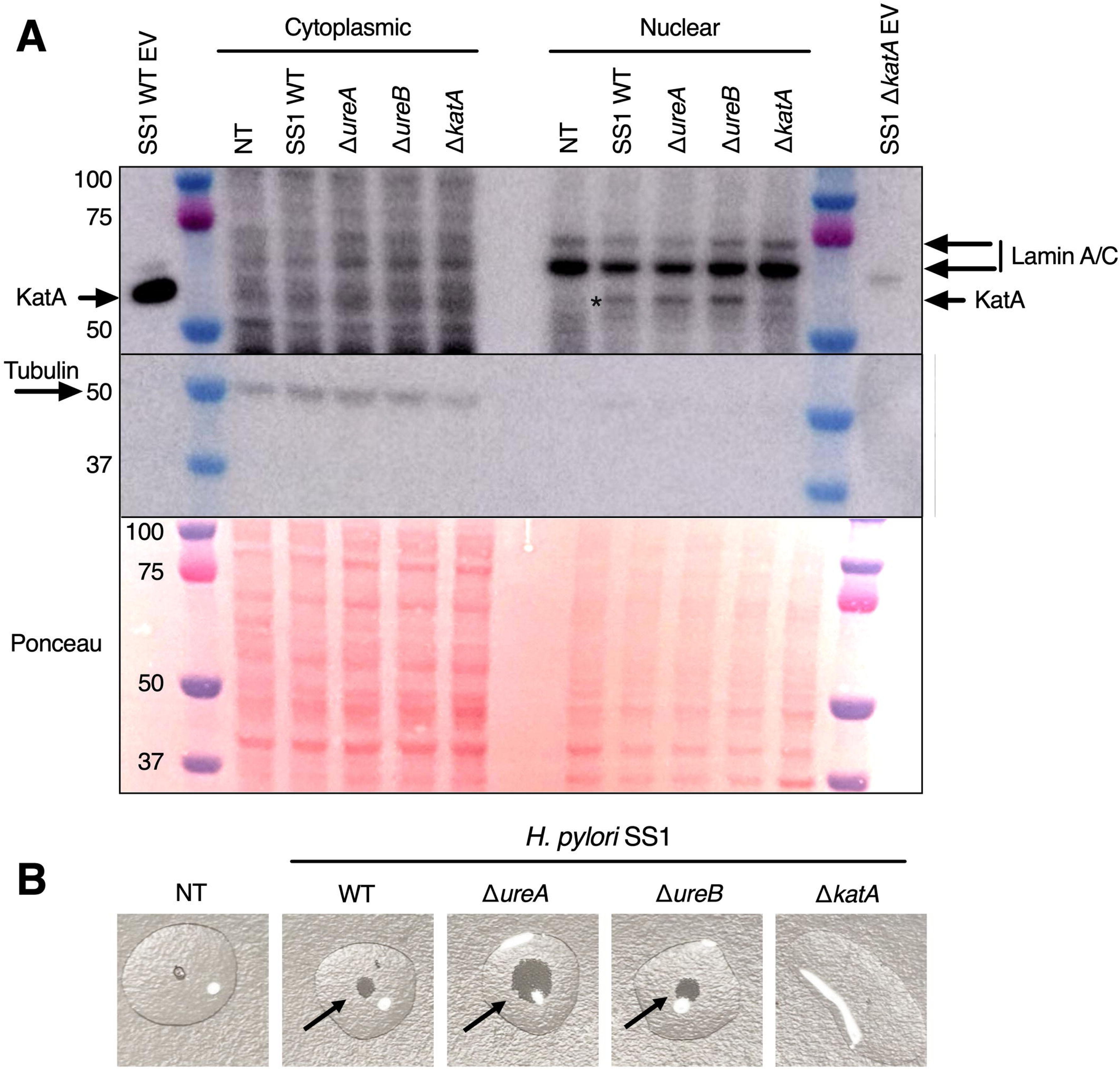
Catalase is recovered in the nuclear fraction of AGS cells exposed to EVs. (A) Western blot analyses of cytoplasmic and nuclear fractions from AGS cells that had been incubated for 24 hours with EVs (100 µg/ml) from *H. pylori* SS1 WT, Δ*ureA*, Δ*ureB* or Δ*katA* bacteria. Samples were probed with antibodies against Lamin A/C (nuclear marker, 74 and 63 kDa), KatA (60 kDa) or tubulin (cytoplasmic marker, 50 kDa). One membrane was simultaneously probed with anti-KatA and -Lamin A/C antibodies. EVs from WT or Δ*katA* bacteria were included as controls. NT = not treated. Markers (arrows) and KatA protein (arrows, *) are indicated. Sizes of markers are indicated on the left sides of the images. Ponceau S staining was used to confirm the total protein transferred. Replicate western blots of cytoplasmic and nuclear fractions from AGS cells incubated with *H. pylori* EVs are presented in **Figure S1** (n=3 independent experiments). (B) Qualitative detection of catalase activity in the nuclear fractions of AGS cells. Nuclear fractions of cells that had been either not treated (NT) or incubated with EVs from WT, *H. pylori* SS1 WT, Δ*ureA*, Δ*ureB* or Δ*katA* bacteria were added to 30% (v/v) H_2_O_2_ (n=1 independent experiment). Bubbles indicate catalase activity (black arrows).

KatA was detected in the nuclear fractions from AGS cells that had been incubated with EVs from WT, Δ*ureA* and Δ*ureB* but not those from Δ*katA* bacteria nor in non-treated cells (**Figure 6A**, **S1**). Interestingly, the amount of KatA protein was consistently elevated in the nuclear fractions from AGS cells that had been incubated with EVs from the *H. pylori* Δ*ureA* bacteria (**Figure 6A**, **S1**). Furthermore, these fractions were tested for catalase activity by a qualitative assay in which the formation of bubbles following their addition to H**_2_**O**_2_** indicates a positive sample. We detected catalase activity for the nuclear fractions from AGS cells incubated with EVs from WT, Δ*ureA* and Δ*ureB* but not those from Δ*katA* bacteria nor in non-treated cells (**Figure 6B**). Consistent with the western blot data, the highest levels of catalase activity appeared in the nuclear fractions from AGS cells that had been incubated with Δ*ureA* EVs, a finding that remains unexplained (**Figure 6B**). Importantly, the absence of catalase activity in the nuclear samples from cells incubated with EVs from Δ*katA* bacteria, or left untreated, confirmed that the activity detected was of bacterial rather than host cell origin. We propose that catalase is delivered to the nuclear fraction of AGS cells via bacterial EVs. Nevertheless, further work is required to confirm the entry of catalase into the nucleoplasm and to exclude the possibility that the enzyme derives from material that sediments with the nuclear fraction.

## DISCUSSION

Urease and catalase are among the major virulence factors for many pathogenic bacteria. In *H. pylori*, these factors have been shown to be important for colonization by the bacterium (1–3). Proteomic studies identified urease and catalase subunits within *H. pylori* EVs (30, 31). Furthermore, mass spectrometric analyses revealed that UreA, UreB, and KatA had the topmost abundant unique peptides from *H. pylori* EVs, alongside chaperone protein GroEL and ferritin (45). The present study sought to: characterize EV-associated urease and catalase; determine whether the activities measured in EV preparations are genuinely vesicle-associated; and better understand their potential roles in bacterial pathogenesis.

We confirmed the findings of proteomic studies (30, 31) by western blotting detection of UreA, UreB, and KatA subunits within the EVs from WT *H. pylori* bacteria (Fig. 1E). The absence of UreB from EVs and whole cell sonicates of the Δ*ureA* mutant is readily explained by a polar effect of the insertion on transcription of the downstream *ureB* gene, as *ureA* and *ureB* are co-transcribed from a single promoter. The more informative observation is the converse one: UreA was synthesized and retained in sonicates of the Δ*ureB* mutant yet was not recovered in the EVs of that strain (Fig. 1E). One interpretation is that UreA enters vesicles only as part of the assembled UreA/UreB dodecamer, so that the monomeric subunit present in the Δ*ureB* mutant is either excluded from the vesicle compartment or is insufficiently stable to survive isolation. In light of the chromatography data presented here, a second and equally plausible interpretation is that the UreA detected in WT EV preparations is not vesicle cargo at all, but assembled, soluble urease that adheres to vesicles during purification. Consequently, the unassembled UreA of the Δ*ureB* mutant would lack whatever property of the intact dodecamer mediates that association. Distinguishing these possibilities, by comparing the behavior of WT and Δ*ureB* preparations on size-exclusion columns, or by protease-protection assays, would be interesting avenues for future work.

The central methodological finding of this study is that the two enzyme activities of *H. pylori* EV preparations have different origins (**Figure 2**). Catalase activity was maximal in the fractions containing vesicle particles and did not correlate with total protein. Urease activity in those same vesicle fractions was at background levels and, instead, eluted in later fractions containing few or no particles. Since both enzymes were assayed on the same fractions from the same separation, the contrast is internally controlled. The most plausible explanation for these findings is that *H. pylori* releases soluble urease, a protein that constitutes roughly 10% of its proteome and that is liberated in quantity by autolysis (21). As catalytically active urease forms a 1.1 MDa dodecamer, it would be retained alongside vesicles by the 100 kDa filtration and ultracentrifugation steps conventionally used to prepare EVs. Also, the urease activity in unfractionated EV preparations (1.31 ± 0.321 µM urea/min/mg protein) was within the range previously reported for *H. pylori* 26695 whole cell lysates (0.6-6 µM urea/min/mg protein; (46, 47)), which is what would be expected if the activity derives from the same soluble cytoplasmic enzyme rather than from a selectively packaged vesicular pool. The implication of these findings is that urease activity measured in EV preparations, and by extension the detection of UreA and UreB subunits in EV proteomes previously (29–31), cannot be taken as evidence that urease is packaged as vesicle cargo. This finding has important implications for the wider literature on EV-associated urease, which has generally relied on differential centrifugation and density-independent concentration steps.

Three independent observations support this interpretation. The first is the absence from *H. pylori* EV proteomes of most of the urease maturation machinery. Functional urease requires the accessory proteins encoded by the *ureIEFGH* cluster that lies downstream of *ureAB* (12): UreE serves as a nickel metallochaperone; UreF, UreG and UreH assemble with apo-urease into a GTP-hydrolyzing activation complex that inserts two nickel ions into each active site; and UreI is the pH-gated channel that admits urea to the cytoplasm. Only UreF and UreG have been identified in *H. pylori* EVs (31, 42). If vesicles were loaded with cytoplasmic contents indiscriminately, the full complement of a cluster of abundant, co-expressed proteins would be expected to appear. The second observation is the failure of WT EVs to restore acid survival to urease mutant bacteria (**Figure 3**). Even if EVs carried mature urease, activity would be of little use to neighboring urease-deficient bacteria unless the ammonia generated were produced at, or delivered to, the periplasm of those bacteria. Urease that is free in solution, and diluted across the assay volume, cannot generate the local ammonium cloud that protects the cytoplasm, and UreI-dependent urea entry is in any case a property of the intact bacterial envelope. The data in **Figure 3** are therefore consistent with findings of the size-exclusion chromatography (**Figure 2**).

A third independent line of evidence comes from protease-protection experiments performed in our laboratory on EV preparations from the same bacterial strains (43). In that study, treatment of EVs purified either by ultracentrifugation or by size-exclusion chromatography with proteinase K abolished the UreB signal on western blots, whereas KatA was only partially digested, a residual protected pool remaining in both preparations. Although UreB protein remained detectable by western blotting in size-exclusion-purified EV preparations (43), urease activity was not detectable in the corresponding fractions here. This finding can be explained by the fact that western blotting detects denatured subunits irrespective of their assembly state, so residual surface-adsorbed UreB may persist at levels detectable by western blotting while unable to contribute to the activity of an intact dodecamer. Thus, we conclude that urease is associated with the outside of the vesicle, where it is accessible to protease and, as we show here, separable from the vesicle by size-exclusion chromatography, whereas a proportion of catalase is enclosed within vesicles and co-separates with the particles. The second, soluble peak of catalase activity in fractions 5-9 (**Figure 2B**) is readily accounted for by the surface-accessible pool of KatA detected in those same experiments.

We found that EVs and sonicates from WT bacteria had comparable levels of catalase activity (Fig. 1G). This is different to previous findings in which EV-associated catalase was reported to be significantly higher when compared to whole cell lysates (32), which may be attributed to differences in the preparation of whole cell lysates between the two studies. We also observed some residual H_2_O_2_ decomposition in the EVs and sonicates from Δ*katA* mutant bacteria (Fig. 1G), which we attributed to the actions of other antioxidant proteins, such as alkyl hydroperoxide reductase (48). **Figure 2B** now establishes that a substantial part of this catalase activity is carried by the vesicles per se. It also shows that EV preparations contain a second, soluble pool of catalase eluting in the later fractions, so the specific activity in **Fig. 1G** should be interpreted as a property of the preparation rather than of the vesicles in isolation. We note further that KapA, the twin-arginine-translocated KatA-associated protein required for full catalase activity and for periplasmic catalase localization (19), has not to our knowledge been reported among the proteins identified in published *H. pylori* EV proteomes (29–31, 42). Whether vesicular KatA is therefore fully mature remains to be determined.

It was demonstrated that EV-associated catalase could sufficiently neutralize H**_2_**O**_2_** to allow for survival of catalase-deficient mutants (32). We expanded on those findings by demonstrating that EV-associated catalase can alone restore survival of Δ*katA* mutants to WT levels in the presence of H**_2_**O**_2_** without preincubation of this substance with EVs (**Figure 4**). This demonstrates that EV-associated KatA can protect not only the parental bacteria but also neighboring cells, regardless of their own catalase activity. The contrast with urease is informative, as it shows that catalase supplied on EVs acts on a diffusible substrate in the surrounding medium and can therefore protect at a distance, whereas urease must act within the bacterial envelope to be useful.

Colonization of the gastric mucosa by *H. pylori* leads to chronic inflammation and release of inflammatory cytokines. It has been shown, however, that *H. pylori* can evade phagocytic killing by monocytes, macrophages and neutrophils that are recruited to clear the infection (49). *H. pylori* catalase is able to mitigate the bactericidal effects of the ROS that accumulate within the phagolysosome due to NADPH oxidase (44). To determine the role of EV-associated catalase on survival in phagocytes, differentiated THP-1 cells were co-cultured with *H. pylori* bacteria and EVs from WT and mutant strains. As previously reported (50), *H. pylori* cells persisted in THP-1 cells for up to 24 hours’ incubation (**Figure 5**). Unexpectedly, however, WT and Δ*katA* mutant bacteria on two different strain backgrounds (SS1, 251) were able to survive equally well inside these cells (**Figure 5A, B**), and the addition of EVs from either WT or Δ*katA* mutant bacteria did not increase survival of the Δ*katA* mutant bacteria. To exclude the potential for cell-specific effects, we repeated the experiments with BMDMs. In contrast to the findings for THP-1 cells, no bacterial survival was observed at 24 hours post-incubation (**Figure 5C-F**), which is consistent with a previous study that observed complete killing of *H. pylori* SS1 bacteria after 6 hours in BMDMs (51). We again did not observe any significant differences in survival for WT and Δ*katA* mutant bacteria, on either strain background, with or without the addition of EVs (**Figure 5C-F**). Under the experimental conditions employed here, catalase does not appear to be a determinant of *H. pylori* survival within macrophages. This conclusion differs with an earlier report of Basu and colleagues (44) and may be reconciled by differences in strain background, macrophage types and multiplicity of infection between the studies.

EVs were proposed to act as a delivery mechanism of pathogen effectors into host cells (23). Consistent with this proposal, a previous study reported the nuclear association of *H. pylori* EVs harbouring UreA with the cell nuclei in AGS cells, resulting in alterations in cell morphology and gene expression (52). To further investigate the potential for nuclear delivery of EV-associated enzymes, AGS cells were incubated with EVs from WT and mutant strains, and the cytoplasmic and nuclear fractions analyzed by western blotting. Although we were unable to detect urease subunits in the cytoplasmic or nuclear fractions of cells (data not shown), we could detect KatA in the nuclear fractions of AGS cells that had been incubated with EVs from either WT, Δ*ureA* or Δ*ureB* bacteria (**Figure 6A**), and the enzyme retained catalytic activity in those fractions (**Figure 6B**). This work raises the question of whether enzymatically active catalase can impact on or even access the nucleoplasm. Interestingly, it was found that an effector of *Phytophthora sojae* redirects host catalase from the cytoplasm to the nucleus during infection of a relative of the tobacco plant, by perturbing H**_2_**O**_2_** homeostasis (53). Since nuclear H**_2_**O**_2_** concentrations influence redox-sensitive transcription factor activity (54), local catalase activity could in principle modulate host transcriptional responses. Further work is therefore warranted to: detect the subcellular location of KatA by immunofluorescence or immunoelectron microscopy of intact cells; assess the purity of subcellular fractions using additional markers (e.g. histone H3, calnexin, GAPDH); and quantify EV uptake and catalase activity in these fractions.

In conclusion, we report that *H. pylori* EV preparations possess urease and catalase activities comparable to those of whole bacteria, but that these two activities have different origins. Although catalase activity co-fractionates with vesicles on size-exclusion chromatography, and is therefore genuinely vesicle-associated, urease activity separates from the vesicles and is best explained by soluble enzyme that co-purifies with the particles. This is an important methodological point of some generality for the measurement of enzymatic activities in bacterial EV preparations, showing that enzymes can co-purify efficiently with vesicles under standard isolation conditions. Furthermore, we showed that vesicle-associated catalase is functional, protecting catalase-deficient bacteria against exogenous H**_2_**O**_2_**, whereas EVs confer no corresponding urea-dependent acid resistance on urease mutants. Nevertheless, neither bacterial nor EV-associated catalase prolonged *H. pylori* survival within phagocytes under our conditions. Finally, catalase was recovered in the nuclear fraction of epithelial cells exposed to EVs, an observation whose significance remains open and requires further investigation.

## MATERIALS AND METHODS

### Bacterial strains and culture

Bacterial strains used in this study are listed in Table 1. Strains were routinely cultured on horse blood agar supplemented with antibiotics, as described previously (40). For growth in liquid medium, bacteria were inoculated to an OD600 of 0.05 in Brain Heart Infusion Broth (BD Bacto) with antibiotic supplements (40) and either 0.6% (w/v) β-cyclodextrin (Sigma-Aldrich) for EV isolation (26), or 10% heat-inactivated newborn calf serum (Australian Ethical Biologicals), for all other applications. Cultures were incubated for 16 hours at 37°C under microaerophilic conditions generated by CampyGen gas packs (Oxoid), with shaking at 120 rpm.

**Table 1.**
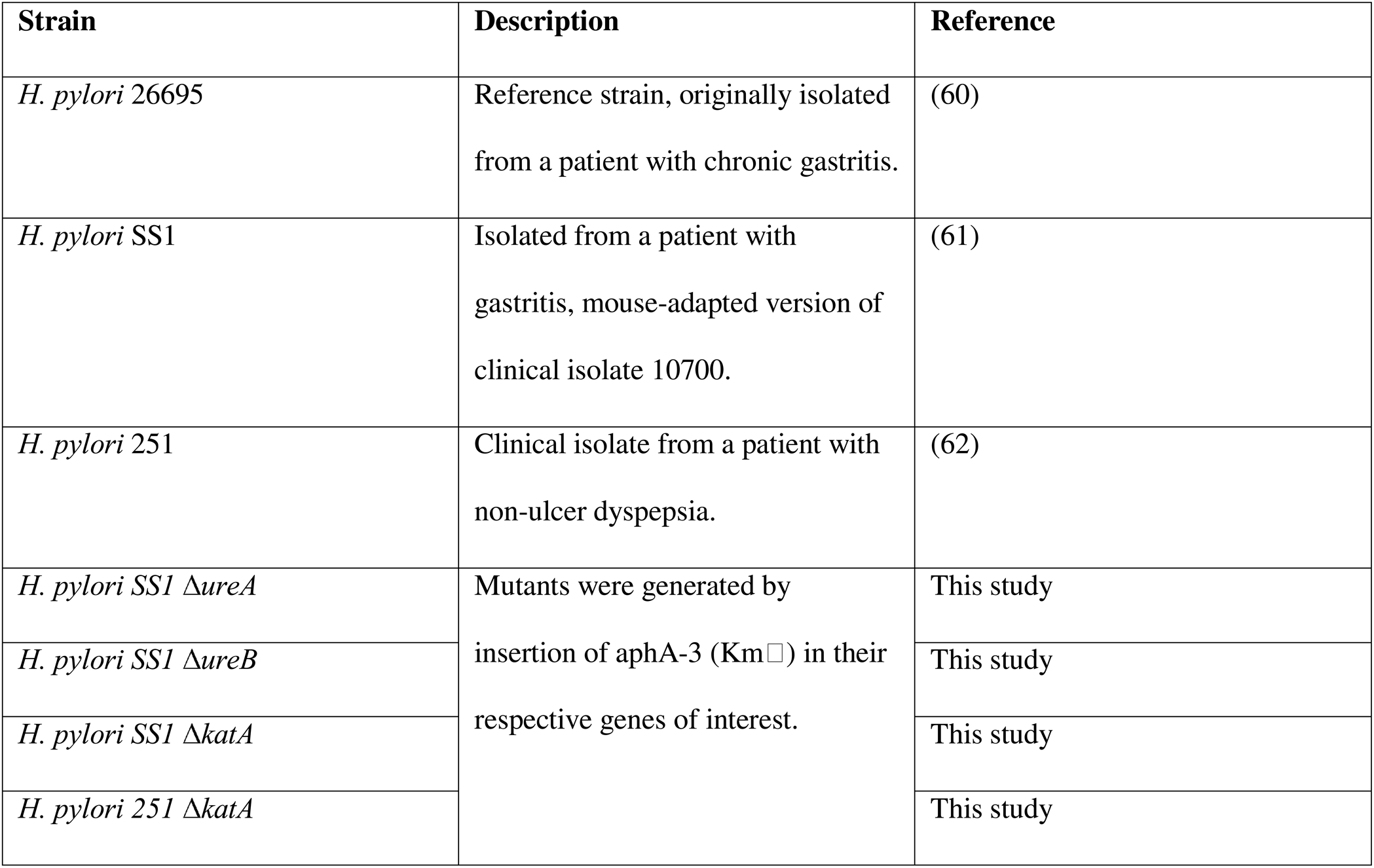
List of all bacterial strains used in this study.

### Cell lines and culture

THP-1 and AGS cells were maintained in complete RPMI medium (10% fetal bovine serum (FBS), 1% (v/v) L-glutamine in RPMI) and were incubated at 37°C with 5% CO2. For experiments, THP-1 cells were seeded at 6x10^5^ cells/ml in 96-well plates and differentiated with 100 ng/ml PMA for 48 hours. AGS cells were seeded at 1.5x10^5^ cells/ml in 6-well plates.

### BMDM isolation

Mice were maintained at the Monash Animal Research Platform, Monash Medical Centre, under specific pathogen-free conditions. Femurs and tibiae collected from C57BL/6 mice were flushed with phosphate-buffered saline (PBS) containing 10% FBS using 27G needles before filtering through 70 µm membranes. Cells were centrifuged at 200 x g for 5 minutes at 4°C and 2 ml of red blood cell lysis buffer (Sigma-Aldrich) was added to pellets for 2 minutes. Lysis buffer was neutralized by the addition of 10 ml of PBS containing 10% FBS and centrifuged. Cells were resuspended in complete RPMI containing 1% (v/v) penicillin/streptomycin and 30% L929 cell conditioned media and seeded directly in 96-well plates at 4x10^6^ cells/ml for experiments.

### Bacterial mutagenesis

*H. pylori* SS1 Δ*ureA* and Δ*ureB* mutants were generated using a random insertional mutant library, comprising 1187 *E. coli* clones, each harboring *H. pylori* genomic DNA fragments into which had been inserted a mini-Tn3 transposon that carry a polar *aphA-3* kanamycin-resistance cassette (55). The cloned DNA was then used to generate a non-exhaustive mutant library of *H. pylori* transformants that were screened for urease activity (55). Δ*ureA* and Δ*ureB* genotypes of urease-negative clones were confirmed by PCR-sequencing, using oligonucleotides that amplify outwards from each end of the kanamycin cassette, as described previously (55). Plasmid DNA was prepared from the corresponding *E. coli* clones and used to transform *H. pylori* SS1 to generate urease-negative transformants. The mutants were further confirmed phenotypically by western blotting (**Figure 1E**).

For the *H. pylori katA* mutants, Primers LG1 and LG2 were used to amplify *katA* from *H. pylori* 26695 (GoTaq DNA polymerase, Promega). Sequences for oligonucleotides used in this study can be found in Supplementary Table S1. Purified PCR products were ligated to pGEM-T Easy (Promega). DNA was amplified from the ligated plasmid using primers MG1 and MG2 (FailSafe PCR system; Lucigen), resulting in a DNA fragment with KpnI and BamHI restriction sites added at positions 316 and 1089 of the *katA* sequence, respectively. Purified DNA amplicons and pUC18 K2 plasmid containing the aphA-3 kanamycin resistance cassette (KmR) (13) were digested using BamHI and KpnI (NEB). The excised KmR cassette and DNA amplicons were purified and ligated using T4 DNA ligase (Promega), generating the pGTkatAK2 plasmid, which features insertion of the cassette into the deleted 773 bp region between positions 316 and 1089 of *katA*. Δ*katA* mutant bacteria were generated on the *H. pylori* SS1 and 251 strain backgrounds by natural transformation using pGTkatAK2, as described previously (56). Chromosomal insertion of KmR into *katA* was confirmed via sequencing with primers LG1 and LG2 (Micromon, Monash University).

### EV isolation and sonicate preparation

Overnight *H. pylori* cultures (500 ml) were grown and centrifuged at 3,220 x g for 20 minutes at 4°C. Pelleted bacteria were washed twice in PBS then resuspended in 5 ml of PBS and lysed using a sonication probe on pulse cycle (15 seconds on, 30 seconds off) until the solution turned clear; all sonicated preparations were performed on ice. Culture supernatants were filtered through 0.22 µm membranes and subjected to tangential flow filtration (TFF) through 100 kDa MWCO filters (Vivaflow® TFF Cassette PES, Sartorius). Concentrated supernatants were ultracentrifuged at 100,000 x g for 2 hours at 4°C. Pellets were resuspended in approximately 3 ml of remaining supernatant and further concentrated by centrifugation through 100 kDa MWCO filter units at 3,220 x g at 4°C (Amicon® Ultra-4, Merck Millipore). EV pellets were resuspended in sterile PBS (0.5 ml). Total protein concentrations were determined by Qubit Protein Assay Kit (Invitrogen). Size distribution and particle analysis of EVs was performed by NTA using a NanoSight NS300 instrument (Malvern Panalytical; Materials Characterisation and Fabrication Platform, University of Melbourne). EV preparations were stored at -20°C until used.

### Size-exclusion chromatography of EV preparations

To determine whether the urease and catalase activities of EV preparations were vesicle-associated, WT EV preparations were resolved by size-exclusion chromatography (qEV single original/70 nm column, Izon Science), according to the manufacturer’s instructions. Fractions were collected sequentially and assayed in parallel for: particle number by NTA; total protein, using the Qubit Protein Assay Kit (Invitrogen); and urease and catalase activities, reported as raw absorbance readings (A_540_ and ΔA_240_, respectively).

### Qualitative urease assay

EV and sonicated preparations (10 µl) were resuspended in 490 µl of filter-sterilized (0.22 µm) urea-indole medium containing 0.3% (w/v) L-tryptophan, 0.1% (w/v) potassium dihydrogen phosphate, 0.1% (w/v) dipotassium phosphate, 0.5% (w/v) NaCl, 2% (w/v) urea, 1% (v/v) ethanol and 0.0025% (w/v) phenol red. Color development was assessed at room temperature.

### Quantitative urease assay

Quantitative measurements of urease activity were determined as described previously (57) with the following modifications. Protein preparations (20 µg) were added to PBS to a total volume of 30 µl prior to the addition of urea-indole medium (270 µl) in 96-well microplates and incubated at 28°C with orbital shaking at 100 rpm. Measurements (A540) were taken every minute for a total of 2 hours (CLARIOstar; BMG Labtech). The initial and final absorbance values were used to determine the rate of color change for each sample. A linear regression standard curve was constructed using urease enzyme (0.1-0.01 units) from *Canavalia ensiformis* as a standard (Sigma-Aldrich). Values were expressed as µmol urea hydrolyzed per minute per mg protein.

### Qualitative catalase assay

Equal volumes of samples were added to a drop (20 µl) of 30% (v/v) hydrogen peroxide solution on a glass slide. A positive reaction was indicated by the rapid production of bubbles. PBS was used as a negative control.

### Quantitative catalase assay

Quantitative measurements of catalase activity were determined as described previously (58) with the following modifications. Protein preparations (5 µg) were added to PBS to a total volume of 30 µl in 96-well quartz microplates (Greiner Bio-One) prior to the addition of 10 mM H_2_O_2_ (270 µl). The decomposition of H_2_O_2_ was measured spectrophotometrically (A240) on a microplate reader (CLARIOstar; BMG Labtech) set to 25°C with path length correction enabled. Plates were read every 30 seconds for 5 minutes and the absorbance values at 0 and 2 minutes used to determine the change in absorbance per minute for each sample. The rate of hydrogen peroxide decomposition was determined using the Beer-Lambert law (59), with a molar extinction coefficient of 43.6 M^-1^ cm^-1^. Values were expressed as µmol H_2_O_2_ decomposed per minute per mg protein.

### ROS stress survival assay

*H. pylori* survival in response to ROS stress was determined as described previously (32) with the following modifications. EVs (40 µg/ml) were added to 5x10^4^ *H. pylori* SS1 WT and ΔkatA mutant bacteria in 50 µl total volume prior to addition of 1 mM H_2_O_2_ (150 µl) or sterile PBS for control samples. Bacteria were incubated for 1 hour at 37°C and plated on horse blood agar plates and incubated for 4-5 days to determine the CFUs.

### Acid survival assay

*H. pylori* SS1 WT, Δ*ureA* and Δ*ureB* bacteria (5x10^4^ bacteria/ml) were incubated with or without WT EVs (50 µg/ml) prior to the addition of citrate buffer at either pH 3.0 or pH 5.0, with or without 10 mM urea. Cells were incubated for 2 hours at 37°C, then serially diluted and plated on horse blood agar for 4-5 days to determine viable counts.

### Phagocytosis survival assay

Cells were incubated with *H. pylori* bacteria (multiplicity of infection = 10:1, as determined by plate counting) in media without antibiotics. Plates were centrifuged at 100 x g for 3 minutes at room temperature to synchronize phagocytosis and incubated for 1 hour. Cells were treated with gentamicin (0.1 mg/ml) to kill extracellular bacteria. The antibiotic was removed after 1 hour and replaced with complete RPMI and the macrophages incubated for varying times. At each timepoint, supernatants were collected and cells lysed with 0.1% (w/v) saponin for 15 minutes at 37°C. Liberated intracellular bacteria were collected and plated on horse blood agar plates for 4-5 days to determine the CFUs.

### Nuclear fractionation

AGS cells were washed twice in PBS before the addition of EVs (100 µg/ml) and incubated for 24 hours. Nuclear and cytoplasmic fractions were collected using the Nuclear Extraction Kit (Abcam, ab113474), as per the manufacturer’s instructions. Total protein concentrations were determined by Qubit Protein Assay Kit (Invitrogen). Fractionation was verified in every experiment by western blotting for Lamin A/C (nuclear) and tubulin (cytoplasmic).

### SDS-PAGE and western blotting

Samples were resuspended in Laemmli buffer (90% (v/v) 4X Laemmli buffer (BioRad), 10% (v/v) 2-mercaptoethanol) and heated for 10 minutes at 90°C. Samples were loaded onto NuPAGE™ 4-12% gradient polyacrylamide gels (Invitrogen) using 20 µg protein/well and 5 µg protein/well for cell fractions and EVs, respectively. Samples were separated in MES running buffer (Invitrogen) at 70 V for 10 minutes, then 120 V for 90 minutes. Separated proteins were transferred onto 0.45 µm PVDF membranes by electroblotting in transfer buffer (25 mM Tris, 192 mM glycine, 20% (v/v) methanol) at 100 V for 70 minutes. Protein loading was assessed by staining membranes with Ponceau S (0.2% (w/v) Ponceau S, 1% (v/v) acetic acid) for 10 minutes with shaking. Membranes were blocked in 5% (w/v) bovine serum albumin (BSA) in TBST (20 mM Tris, 150 mM NaCl, 0.1% (v/v) Tween 20) for 1 hour, then incubated in 3% (w/v) BSA in TBST overnight at 4°C with the following antibodies: mouse anti-Lamin A/C (CST), rat anti-tubulin (Abcam), rabbit anti-*H. pylori* UreA (40), rabbit anti-*Helicobacter felis* UreB (40), or mouse anti-*H. pylori* KatA (41) (for antibody sources and dilutions, see Table S2). Membranes were then incubated in 3% BSA in TBST containing the appropriate HRP-conjugated secondary antibodies for 2 hours at room temperature (see Table S2) and developed with Amersham ECL Western Blotting Detection Reagent (GE Healthcare), then imaged using an Amersham Imager 680 (GE Healthcare).

## AUTHOR CONTRIBUTIONS AND STATEMENTS

NC, LG and RLF were involved in the conception or design of the study. NC, LG, AC, JE, APG, PJJ and RLF were involved in the acquisition, analysis, or interpretation of the data. NC, LG, and RLF were involved in the writing of the manuscript.

## Data availability statement

All data and unique reagents used in this Article are available from the authors upon reasonable request.

## Ethics approval statement

All the research was approved by the Monash University’s Institutional Biosafety Committee. All animal procedures complied with the guidelines approved by the Monash Medical Centre Animal Ethics Committee (MMCB/2020/42).

## REFERENCES

1. Eaton KA, Brooks CL, Morgan DR, Krakowka S. 1991. Essential role of urease in pathogenesis of gastritis induced by *Helicobacter pylori* in gnotobiotic piglets. Infection and Immunity 59:2470–2475.

2. Tsuda M, Karita M, Morshed MG, Okita K, Nakazawa T. 1994. A urease-negative mutant of *Helicobacter pylori* constructed by allelic exchange mutagenesis lacks the ability to colonize the nude mouse stomach. Infection and Immunity 62:3586–3589.

3. Harris AG, Wilson JE, Danon SJ, Dixon MF, Donegan K, Hazell SL. 2003. Catalase (KatA) and KatA-associated protein (KapA) are essential to persistent colonization in the *Helicobacter pylori* SS1 mouse model. Microbiology 149:665–672.

4. Bauerfeind P, Garner R, Dunn BE, Mobley HL. 1997. Synthesis and activity of *Helicobacter pylori* urease and catalase at low pH. Gut 40:25–30.

5. Mahawar M, Tran V, Sharp JS, Maier RJ. 2011. Synergistic roles of *Helicobacter pylori* methionine sulfoxide reductase and GroEL in repairing oxidant-damaged catalase *. Journal of Biological Chemistry 286:19159–19169.

6. Marshall BJ, Barrett LJ, Prakash C, McCallum RW, Guerrant RL. 1990. UreA protects *Helicobacter* (*Campylobacter*) *pylori* from the bactericidal effect of acid. Gastroenterology 99:697–702.

7. Ferrero RL, Lee A. 1991. The importance of urease in acid protection for the gastric-colonising bacteria *Helicobacter pylori* and *Helicobacter felis* sp. Nov. Microbial Ecology in Health and Disease 4:121–134.

8. Labigne A, Cussac V, Courcoux P. 1991. Shuttle cloning and nucleotide sequences of *Helicobacter pylori* genes responsible for urease activity. Journal of Bacteriology 173:1920–1931.

9. Hu LT, Mobley HL. 1990. Purification and N-terminal analysis of urease from *Helicobacter pylori*. Infection and Immunity 58:992–998.

10. Ha N-C, Oh S-T, Sung JY, Cha KA, Lee MH, Oh B-H. 2001. Supramolecular assembly and acid resistance of *Helicobacter pylori* urease. Nature Structural Biology 8:505–509.

11. Voland P, Weeks DL, Marcus EA, Prinz C, Sachs G, Scott D. 2003. Interactions among the seven *Helicobacter pylori* proteins encoded by the urease gene cluster. American Journal of Physiology Gastrointestinal and Liver Physiology 284:G96–g106.

12. Cussac V, Ferrero RL, Labigne A. 1992. Expression of *Helicobacter pylori* urease genes in *Escherichia coli* grown under nitrogen-limiting conditions. Journal of Bacteriology 174:2466–2473.

13. Skouloubris S, Thiberge JM, Labigne A, De Reuse H. 1998. The *Helicobacter pylori* UreI protein is not involved in urease activity but is essential for bacterial survival in vivo. Infection and Immunity 66:4517–4521.

14. Koch KN, Hartung ML, Urban S, Kyburz A, Bahlmann AS, Lind J, Backert S, Taube C, Müller A. 2015. *Helicobacter* urease-induced activation of the TLR2/NLRP3/IL-18 axis protects against asthma. Journal of Clinical Investigation 125:3297–3302.

15. Hazell SL, Evans DJ, Jr., Graham DY. 1991. *Helicobacter pylori* catalase. Journal of General Microbiology 137:57–61.

16. Odenbreit S, Wieland B, Haas R. 1996. Cloning and genetic characterization of *Helicobacter pylori* catalase and construction of a catalase-deficient mutant strain. Journal of Bacteriology 178:6960–6967.

17. Harris AG, Hinds FE, Beckhouse AG, Kolesnikow T, Hazell SL. 2002. Resistance to hydrogen peroxide in *Helicobacter pylori*: Role of catalase (KatA) and Fur, and functional analysis of a novel gene product designated ‘KatA-associated protein’, KapA (hp0874). Microbiology 148:3813–3825.

18. Vanet A, Labigne A. 1998. Evidence for specific secretion rather than autolysis in the release of some *Helicobacter pylori* proteins. Infection and Immunity 66:1023–1027.

19. Harris AG, Hazell SL. 2003. Localisation of *Helicobacter pylori* catalase in both the periplasm and cytoplasm, and its dependence on the twin-arginine target protein, KapA, for activity. FEMS Microbiology Letters 229:283–289.

20. Bode G, Malfertheiner P, Nilius M, Lehnhardt G, Ditschuneit H. 1989. Ultrastructural localisation of urease in outer membrane and periplasm of *Campylobacter pylori*. Journal of Clinical Pathology 42:778.

21. Phadnis SH, Parlow MH, Levy M, Ilver D, Caulkins CM, Connors JB, Dunn BE. 1996. Surface localization of *Helicobacter pylori* urease and a heat shock protein homolog requires bacterial autolysis. Infection and Immunity 64:905–912.

22. Richter C, Mukherjee O, Ermert D, Singh B, Su Y-C, Agarwal V, Blom AM, Riesbeck K. 2016. Moonlighting of *Helicobacter pylori* catalase protects against complement-mediated killing by utilising the host molecule vitronectin. Scientific Reports 6:24391.

23. Kaparakis-Liaskos M, Ferrero RL. 2015. Immune modulation by bacterial outer membrane vesicles. Nature Reviews Immunology 15:375–387.

24. Toyofuku M, Nomura N, Eberl L. 2019. Types and origins of bacterial membrane vesicles. Nature Reviews Microbiology 17:13–24.

25. Schwechheimer C, Kuehn MJ. 2015. Outer-membrane vesicles from Gram-negative bacteria: biogenesis and functions. Nature Reviews Microbiology 13:605–619.

26. Kaparakis M, Turnbull L, Carneiro L, Firth S, Coleman HA, Parkington HC, Le Bourhis L, Karrar A, Viala J, Mak J, Hutton ML, Davies JK, Crack PJ, Hertzog PJ, Philpott DJ, Girardin SE, Whitchurch CB, Ferrero RL. 2010. Bacterial membrane vesicles deliver peptidoglycan to NOD1 in epithelial cells. Cellular Microbiology 12:372–385.

27. Irving AT, Mimuro H, Kufer TA, Lo C, Wheeler R, Turner LJ, Thomas BJ, Malosse C, Gantier MP, Casillas LN, Votta BJ, Bertin J, Boneca IG, Sasakawa C, Philpott DJ, Ferrero RL, Kaparakis-Liaskos M. 2014. The immune receptor NOD1 and kinase RIP2 interact with bacterial peptidoglycan on early endosomes to promote autophagy and inflammatory signaling. Cell Host & Microbe 15:623–635.

28. Bitto NJ, Chapman R, Pidot S, Costin A, Lo C, Choi J, D’Cruze T, Reynolds EC, Dashper SG, Turnbull L, Whitchurch CB, Stinear TP, Stacey KJ, Ferrero RL. 2017. Bacterial membrane vesicles transport their DNA cargo into host cells. Scientific Reports 7:7072.

29. Mullaney E, Brown PA, Smith SM, Botting CH, Yamaoka YY, Terres AM, Kelleher DP, Windle HJ. 2009. Proteomic and functional characterization of the outer membrane vesicles from the gastric pathogen *Helicobacter pylori*. Proteomics–Clinical Applications 3:785–796.

30. Turner L, Praszkier J, Hutton ML, Steer D, Ramm G, Kaparakis-Liaskos M, Ferrero RL. 2015. Increased outer membrane vesicle formation in a *Helicobacter pylori* tolB mutant. Helicobacter 20:269–283.

31. Zavan L, Bitto NJ, Johnston EL, Greening DW, Kaparakis-Liaskos M. 2019. *Helicobacter pylori* growth stage determines the size, protein composition, and preferential cargo packaging of outer membrane vesicles. Proteomics 19:1800209.

32. Lekmeechai S, Su Y-C, Brant M, Alvarado-Kristensson M, Vallström A, Obi I, Arnqvist A, Riesbeck K. 2018. *Helicobacter pylori* outer membrane vesicles protect the pathogen from reactive oxygen species of the respiratory burst. Frontiers in Microbiology, 9:1837.

33. Chew Y, Chung H-Y, Lin P-Y, Wu D-C, Huang S-K, Kao M-C. 2021. Outer membrane vesicle production by *Helicobacter pylori* represents an approach for the delivery of virulence factors CagA, VacA and UreA into human gastric adenocarcinoma (AGS) cells. International Journal of Molecular Sciences 22:3942.

34. Ciofu O, Beveridge TJ, Kadurugamuwa J, Walther-Rasmussen J, Høiby N. 2000. Chromosomal beta-lactamase is packaged into membrane vesicles and secreted from *Pseudomonas aeruginosa*. Journal of Antimicrobial Chemotherapy 45:9–13.

35. Bauman SJ, Kuehn MJ. 2006. Purification of outer membrane vesicles from *Pseudomonas aeruginosa* and their activation of an IL-8 response. Microbes and Infection 8:2400–2408.

36. Elhenawy W, Debelyy MO, Feldman MF. 2014. Preferential packing of acidic glycosidases and proteases into Bacteroides outer membrane vesicles. mBio 5:e00909–14.

37. Wai SN, Lindmark B, Söderblom T, Takade A, Westermark M, Oscarsson J, Jass J, Richter- Dahlfors A, Mizunoe Y, Uhlin BE. 2003. Vesicle-mediated export and assembly of pore- forming oligomers of the enterobacterial ClyA cytotoxin. Cell 115:25–35.

38. Keenan J, Day T, Neal S, Cook B, Perez-Perez G, Allardyce R, Bagshaw P. 2000. A role for the bacterial outer membrane in the pathogenesis of *Helicobacter pylori* infection. FEMS Microbiology Letters 182:259–264.

39. Winter J, Letley D, Rhead J, Atherton J, Robinson K. 2014. *Helicobacter pylori* membrane vesicles stimulate innate pro- and anti-inflammatory responses and induce apoptosis in Jurkat T cells. Infection and Immunity 82:1372–1381.

40. Ferrero RL, Thiberge J-M, Huerre M, Labigne A. 1994. Recombinant antigens prepared from the urease subunits of *Helicobacter* spp.: Evidence of protection in a mouse model of gastric infection. Infection and Immunity 62:4981–4989.

41. Radcliff FJ, Hazell SL, Kolesnikow T, Doidge C, Lee A. 1997. Catalase, a novel antigen for *Helicobacter pylori* vaccination. Infection and Immunity 65:4668–4674.

42. Johnston EL, Guy-Von Stieglitz S, Zavan L, Cross J, Greening DW, Hill AF, Kaparakis- Liaskos M. 2024. The effect of altered pH growth conditions on the production, composition, and proteomes of *Helicobacter pylori* outer membrane vesicles. Proteomics 24:e2300269.

43. Emery JK, Nemidkanam V, Colon N, Friesen KRJ, Le LHM, Cramond AR, Yap M, Barbosa MS, Wray-McCann G, McGee DJ, Castaño-Rodríguez N, Tong D, Skene C, Terradot L, Ferrero RL. 2026. Outer membrane vesicles mediate the secretion and nuclear trafficking of a bacterial nucleomodulin. Journal of Extracellular Vesicles 15:e70286.

44. Basu M, Czinn SJ, Blanchard TG. 2004. Absence of catalase reduces long-term survival of *Helicobacter pylori* in macrophage phagosomes. Helicobacter 9:211–216.

45. Palacios E, Lobos-González L, Guerrero S, Kogan MJ, Shao B, Heinecke JW, Quest AFG, Leyton L, Valenzuela-Valderrama M. 2023. *Helicobacter pylori* outer membrane vesicles induce astrocyte reactivity through nuclear factor-κappa B activation and cause neuronal damage in vivo in a murine model. Journal of Neuroinflammation 20:66.

46. Stähler FN, Ganter L, Lederer K, Kist M, Bereswill S. 2005. Mutational analysis of the *Helicobacter pylori* carbonic anhydrases. FEMS Immunology & Medical Microbiology 44:183–189.

47. Valenzuela-Valderrama M, Cerda-Opazo P, Backert S, González MF, Carrasco-Véliz N, Jorquera-Cordero C, Wehinger S, Canales J, Bravo D, Quest AFG. 2019. The *Helicobacter* pylori urease virulence factor is required for the induction of hypoxia-induced Factor-1α in gastric cells. Cancers 11:799.

48. Wang G, Alamuri P, Maier RJ. 2006. The diverse antioxidant systems of *Helicobacter pylori*. Molecular Microbiology 61:847–860.

49. Borlace GN, Jones HF, Keep SJ, Butler RN, Brooks DA. 2011. *Helicobacter pylori* phagosome maturation in primary human macrophages. Gut Pathogens 3:3.

50. Wang YH, Wu JJ, Lei HY. 2009. The autophagic induction in *Helicobacter pylori*-infected macrophage. Experimental Biology and Medicine (Maywood, N.J.). 234:171–180.

51. Philipson CW, Bassaganya-Riera J, Viladomiu M, Kronsteiner B, Abedi V, Hoops S, Michalak P, Kang L, Girardin SE, Hontecillas R. 2015. Modeling the regulatory mechanisms by which NLRX1 modulates innate immune responses to *Helicobacter pylori* infection. PLOS One 10:e0137839.

52. Lee JH, Jun SH, Kim J-M, Baik SC, Lee JC. 2015. Morphological changes in human gastric epithelial cells induced by nuclear targeting of *Helicobacter pylori* urease subunit A. Journal of Microbiology 53:406–414.

53. Zhang M, Li Q, Liu T, Liu L, Shen D, Zhu Y, Liu P, Zhou J-M, Dou D. 2015. Two cytoplasmic effectors of *Phytophthora sojae* regulate plant cell death via interactions with plant catalases. Plant Physiology 167:164–175.

54. Ma Q. 2013. Role of nrf2 in oxidative stress and toxicity. Annu Rev Pharmacol Toxicol 53:401–426.

55. Jenks PJ, Chevalier C, Ecobichon C, Labigne A. 2001. Identification of nonessential *Helicobacter pylori* genes using random mutagenesis and loop amplification. Research in Microbiology 152:725–734.

56. Wang Y, Roos KP, Taylor DE. 1993. Transformation of *Helicobacter pylori* by chromosomal metronidazole resistance and by a plasmid with a selectable chloramphenicol resistance marker. Journal of General Microbiology 139:2485–2493.

57. Onal Okyay T, Frigi Rodrigues D. 2013. High throughput colorimetric assay for rapid urease activity quantification. Journal of Microbiological Methods 95:324–326.

58. Alyamani EJ, Brandt P, Pena JA, Major AM, Fox JG, Suerbaum S, Versalovic J. 2007. *Helicobacter hepaticus* catalase shares surface-predicted epitopes with mammalian catalases. Microbiology 153:1006–1016.

59. Beers RF, Jr., Sizer IW. 1952. A spectrophotometric method for measuring the breakdown of hydrogen peroxide by catalase. Journal of Biological Chemistry 195:133–140.

60. Tomb JF, White O, Kerlavage AR, Clayton RA, Sutton GG, Fleischmann RD, Ketchum KA, Klenk HP, Gill S, Dougherty BA, Nelson K, Quackenbush J, Zhou L, Kirkness EF, Peterson S, Loftus B, Richardson D, Dodson R, Khalak HG, Glodek A, McKenney K, Fitzegerald LM, Lee N, Adams MD, Hickey EK, Berg DE, Gocayne JD, Utterback TR, Peterson JD, Kelley JM, Cotton MD, Weidman JM, Fujii C, Bowman C, Watthey L, Wallin E, Hayes WS, Borodovsky M, Karp PD, Smith HO, Fraser CM, Venter JC. 1997. The complete genome sequence of the gastric pathogen *Helicobacter pylori*. Nature 388:539–547.

61. Lee A, O’Rourke J, De Ungria MC, Robertson B, Daskalopoulos G, Dixon MF. 1997. A standardized mouse model of *Helicobacter pylori* infection: Introducing the Sydney strain. Gastroenterology 112:1386–1397.

62. Philpott DJ, Belaid D, Troubadour P, Thiberge JM, Tankovic J, Labigne A, Ferrero RL. 2002. Reduced activation of inflammatory responses in host cells by mouse-adapted *Helicobacter pylori* isolates. Cellular Microbiology 4:285–296.

