## Supplemental material for "Catalase is enzymatically active in *Helicobacter pylori* outer membrane vesicles and is detected in nuclear fractions of gastric epithelial cells"

**Table S1.** List of oligonucleotides used in this study.

| **Name** | **Sequence 5’🡪 3’** |
| --- | --- |
| LG1 | GATGTGAAACAAACCACTGC |
| LG2 | CAGCTTTCTTGAAATGCTCC |
| MG1 | CGGGATCCCACTCTTCTAGCAGAGATGG |
| MG2 | GGGGTACCCATCCGCACTGCCTCTTTC |

**Table S2.** List of antibodies

| **Target** | **Species** | **Company** | **Cat no./source** | **Dilution** |
| --- | --- | --- | --- | --- |
| Lamin A/C | Mouse | CST | 4777s | 1:2000 |
| Tubulin | Rat | Abcam | Ab6160 | 1:2000 |
| UreA | Rabbit | - | (Ferrero et al., 1994)^#^ | 1:2500 |
| UreB | Rabbit | - | (Ferrero et al., 1994) | 1:2500 |
| KatA | Rabbit | - | Prof. Dianna Hocking, CSL Limited (unpublished data) | 1:1000 |
| Rabbit IgG (H+L), HRP | Goat | Invitrogen | 31460 | 1:2000 |
| Mouse IgG (H+L), HRP | Rabbit | Invitrogen | 31450 | 1:2000 |
| Rat IgG Antibody, HRP | Goat | Chemicon | AP136P | 1:2000 |

^#^ FERRERO, R. L., THIBERGE, J.-M., HUERRE, M. & LABIGNE, A. 1994. Recombinant antigens prepared from the urease subunits of *Helicobacter* spp.: evidence of protection in a mouse model of gastric infection. *Infection and Immunity,* 62**,** 4981-4989.
