## Supplementary figures and images for "Catalase is enzymatically active in *Helicobacter pylori* outer membrane vesicles and is detected in nuclear fractions of gastric epithelial cells"

### Figure S1

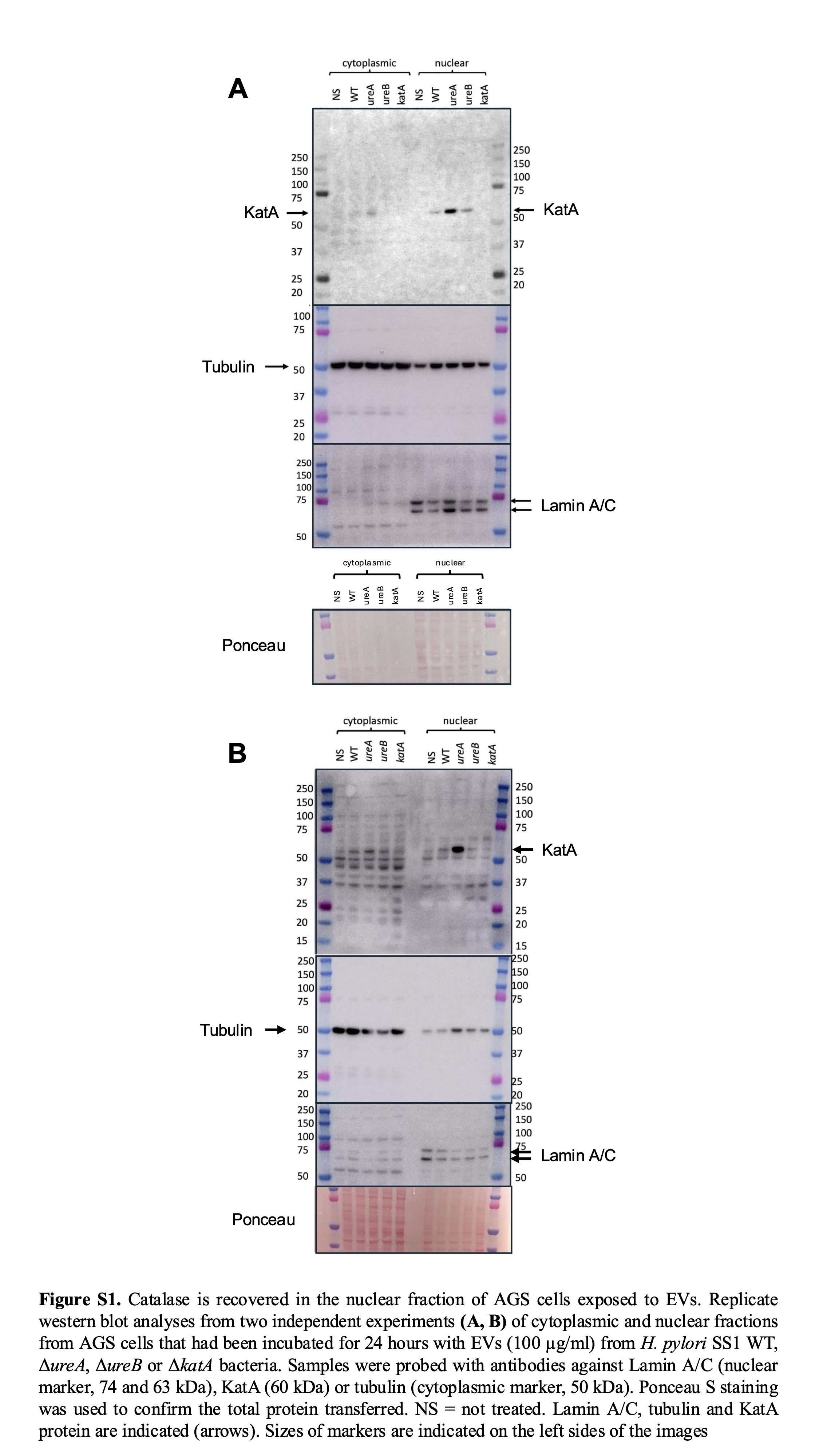
